# Integrating fetal heart rate variability with neonatal epigenome-wide association analysis: a pipeline connecting systems physiology and epigenetics

**DOI:** 10.64898/2026.12.08.772372

**Authors:** Ritika Sharma, Theo K. Bammler, James W. MacDonald, María Sol Molinet, Silvia M. Lobmaier, Marta C. Antonelli, Martin G. Frasch

**Author notes:** Corresponding author: Martin G. Frasch.

## Abstract

Prenatal stress leaves epigenetic footprints detectable at birth, yet the relationship between fetal autonomic regulation and neonatal epigenetic patterns remains unexplored. Here we present a methodological pipeline that integrates fetal heart rate variability (HRV) features derived from transabdominal electrocardiography (taECG) at 32 weeks’ gestation with epigenome-wide association study (EWAS) data from neonatal buccal samples in a prospective cohort of chronically stressed pregnant women and matched controls (N = 114). Using principal component analysis to identify non-redundant HRV features and differentially methylated region (DMR) analysis, we identified 31 genes annotated to DMRs significantly associated with four HRV metrics spanning Poincaré plot geometry, time-domain, frequency-domain, and heart rate asymmetry indices. These associations were present at birth but did not persist at age 2, possibly reflecting cohort attrition rather than biological resolution. The 31 DMR-associated genes converge on pathways related to RNA processing and ribosome biogenesis, the integrated stress response, oxidative stress modulation, and inflammatory signaling — pathways consistent with the neuroimmunometabolic framework of neurodevelopmental programming. The HRV domains implicated here overlap with those previously identified as discriminating autism spectrum disorder from typical development and from other psychiatric conditions using machine learning. This work establishes a reproducible analytical framework to connect two traditionally separate fields — systems physiology and epigenetics — and generates testable hypotheses linking prenatal autonomic signatures to epigenetic programming.

## Introduction

Prenatal maternal stress is associated with adverse neurodevelopmental outcomes in offspring, including increased risk for autism spectrum disorder (ASD)^1–3^. The mechanisms by which environmental exposures during fetal development translate into lasting biological effects are thought to involve epigenetic modifications, particularly DNA methylation, which can alter gene expression without changing the underlying sequence^4,5^. Epigenome-wide association studies (EWAS) have identified differentially methylated positions (DMPs) and differentially methylated regions (DMRs) in offspring exposed to prenatal stress, affecting genes involved in neurodevelopment, immune function, and stress response^4,6^.

Independently, heart rate variability (HRV) has emerged as a non-invasive physiological biomarker reflecting autonomic nervous system (ANS) function. Fetal HRV, measurable through transabdominal electrocardiography (taECG), provides a window into the developing autonomic regulatory capacity and is responsive to maternal stress^7,8^. In school-aged children, composite HRV biomarkers incorporating nonlinear measures from multiple signal-analytical domains can differentiate ASD from typically developing peers and from other psychiatric conditions with high accuracy^9^. These findings suggest that HRV captures complex integrative physiological states shaped by prenatal programming.

Despite these parallel lines of evidence, no study to date has systematically examined the association between fetal HRV features and neonatal epigenetic profiles. Connecting these two measurement domains — systems physiology (HRV) and molecular biology (EWAS) — could reveal how prenatal autonomic regulation relates to the epigenetic landscape at birth, potentially identifying molecular correlates of physiological stress signatures.

Here, we present a methodological pipeline to integrate fetal HRV features with neonatal EWAS data. In a prospective cohort of chronically stressed pregnant women and matched controls, we computed 62 HRV metrics from taECG recordings at 32 weeks’ gestation and performed EWAS on neonatal buccal DNA using the Illumina MethylationEPIC array. We used principal component analysis (PCA) and a correlation structure to reduce redundancy among HRV features, then tested associations between non-redundant HRV metrics and DMRs. We also examined whether associations observed at birth persisted at two years of age. Our primary aim is to establish and demonstrate this integrative analytical approach; the biological findings, while hypothesis-generating, require validation in larger cohorts.

## Results

### Cohort characteristics

We enrolled 114 participants — chronically stressed pregnant women (N = 55) and matched controls (N = 59), matched 1:1 for parity, maternal age, and gestational age at study entry — from the Department of Obstetrics and Gynecology at the Technical University of Munich. Maternal stress was assessed using the Perceived Stress Scale (PSS-10; mean 15.6 ± 7.8) and Prenatal Distress Questionnaire (PDQ; mean 12.1 ± 7.2). Fetal stress was quantified via the Fetal Stress Index (FSI; mean 0.16 ± 0.68), derived from bivariate phase-rectified signal averaging of maternal and fetal heart rates^7^. Cohort demographics are summarized in Table 1.

**Table 1.** Cohort characteristics.

| Characteristic | All (N = 114) | Control (N = 59) | Stress (N = 55) |
|---|---|---|---|
| Maternal age, years (mean ± SD) | 34.6 ± 4.5 | 35.1 ± 3.9 | 34.1 ± 5.0 |
| Gestational age at birth, weeks (mean ± SD) | 39.6 ± 1.1 | 39.7 ± 1.1 | 39.6 ± 1.2 |
| PSS-10 score (mean ± SD) | 15.6 ± 7.8 | 9.0 ± 4.2 | 22.7 ± 2.9 |
| PDQ score (mean ± SD) | 12.1 ± 7.2 | 8.9 ± 5.7 | 15.6 ± 7.0 |
| Fetal Stress Index (mean ± SD) | 0.16 ± 0.68 | 0.06 ± 0.66 | 0.26 ± 0.70 |
| Newborn sex, male/female | 62/52 | 31/28 | 31/24 |
| Maternal smoking, N (%) | 7 (6.1%) | 1 (1.7%) | 6 (10.9%) |
| Gestational diabetes, N (%) | 11 (9.6%) | 2 (3.4%) | 9 (16.4%) |
| Autoimmune diseases, N (%) | 15 (13.2%) | 5 (8.5%) | 10 (18.2%) |

### HRV feature selection through dimensionality reduction

Of the 62 computed fetal HRV metrics, ULF and VLF power could not be estimated from the 5-minute analysis windows; we therefore used PCA on the remaining 60 metrics and the recording segment duration (61 variables) to identify groups of highly correlated measures (Fig. 1a). Projecting all metrics onto the first two principal components revealed that HRV metric S (Poincaré plot area) was the most distinct from all other measures (PC1 score < −1). TINN (triangular interpolation of the NN interval histogram), segment durations, mean and median NN interval, and the modified cardiac sympathetic index (CSI) were also separated from the main cluster along PC1.

**Figure 1.**
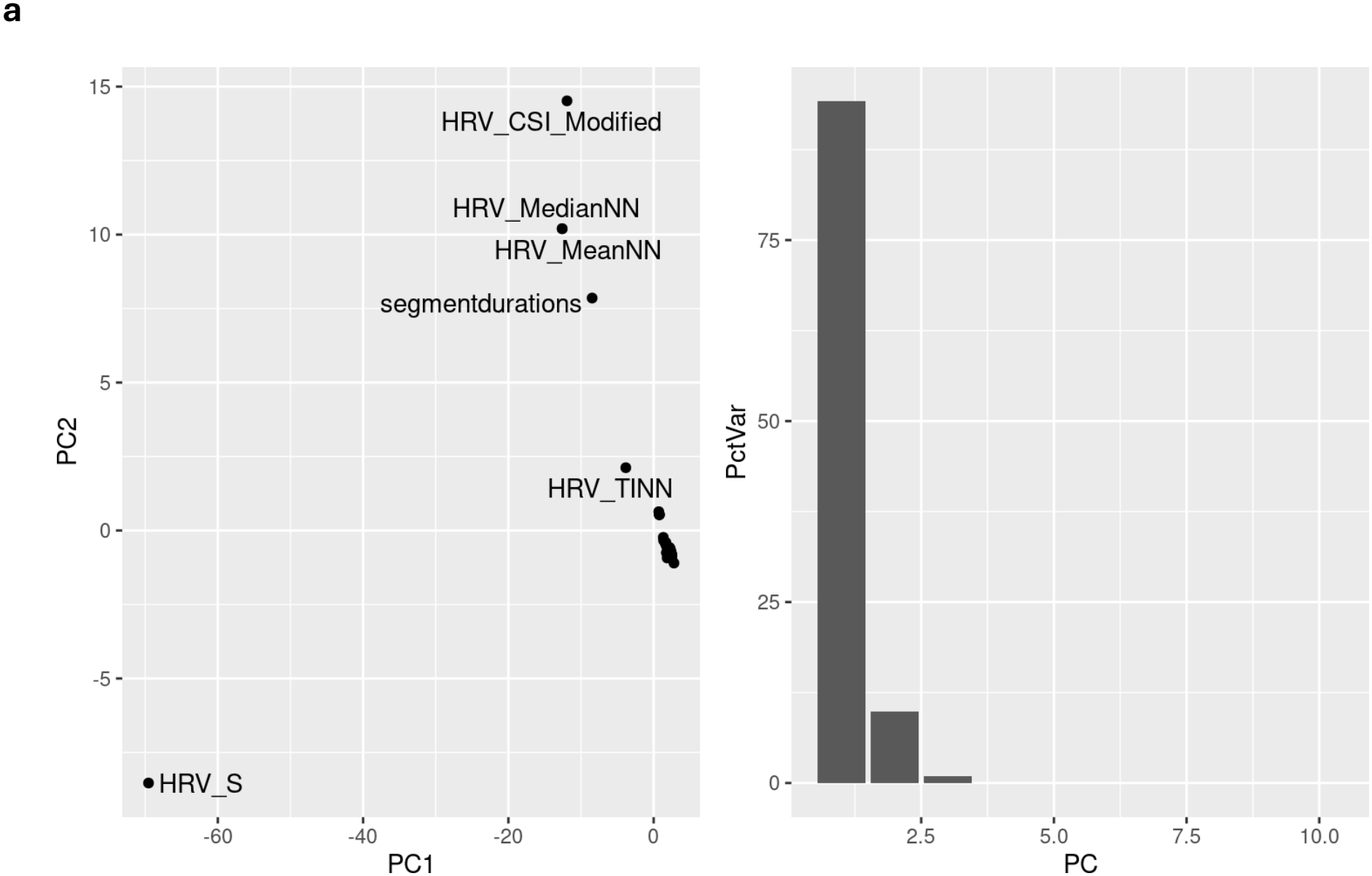
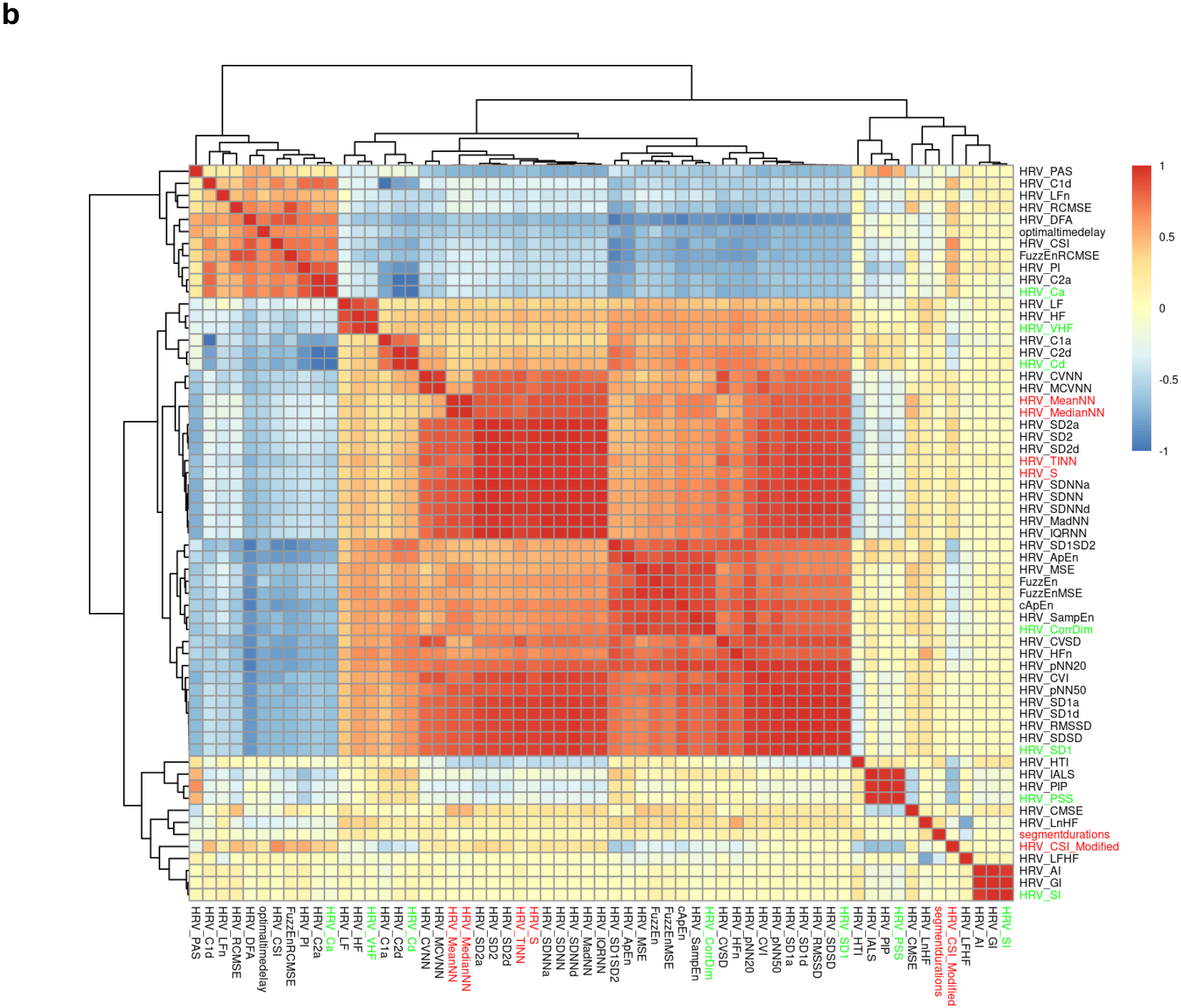
Dimensionality reduction of the fetal HRV metrics. **(a**) Principal component analysis of 61 variables (60 fetal HRV metrics and recording segment duration) computed from fetal taECG recordings at 32 weeks’ gestation (N = 114); the bar plot shows the percentage of variance explained by each component. Poincaré plot area (HRV_S) is the most distinct metric, separated from all others along PC1. TINN, segment durations, mean and median NN interval, and modified CSI are also separated from the main cluster. **(b**) Pairwise Pearson correlation matrix of the same metrics with hierarchical clustering. Red labels, metrics separated in the PCA (PC1 score < −1); green labels, representative members of correlated blocks (HRV_Ca, VHF, Cd, CorrDim, SD1, PSS, SI).

To complement the PCA, we computed pairwise Pearson correlations between the same 61 variables and identified blocks of highly correlated measures (Fig. 1b). From each correlated block, we selected a single representative metric, yielding seven block representatives (HRV_Ca, VHF, Cd, CorrDim, SD1, PSS, SI). These were combined with five of the six PCA-separated metrics (all except the mean NN interval) to produce a final non-redundant set of 12 HRV features (Supplementary Table S5) that captured the information content of the full set while minimizing multiple testing burden. Of these, five produced significant DMRs: TINN, VHF, S, SI, and segment duration. Segment duration describes the analyzed recording rather than fetal autonomic regulation; its 21 DMRs are therefore not interpreted further (they are listed in Supplementary Table S6).

### DMR associations at birth

Using each non-redundant HRV metric as a predictor in DMR analysis, we identified significant DMRs associated with four HRV features spanning distinct signal-analytical domains (Table 2):

● **Time domain**: TINN — baseline width of the RR interval distribution obtained by triangular interpolation (1 DMR).
● **Frequency domain**: VHF — very-high-frequency (0.40–0.50 Hz) spectral power (16 DMRs).
● **Poincaré plot geometry**: S — area of the ellipse described by SD1 and SD2 (π × SD1 × SD2) (1 DMR).
● **Heart rate asymmetry (HRA)**: SI — Slope Index, reflecting asymmetry of the Poincaré plot (2 DMRs).

**Table 2.**
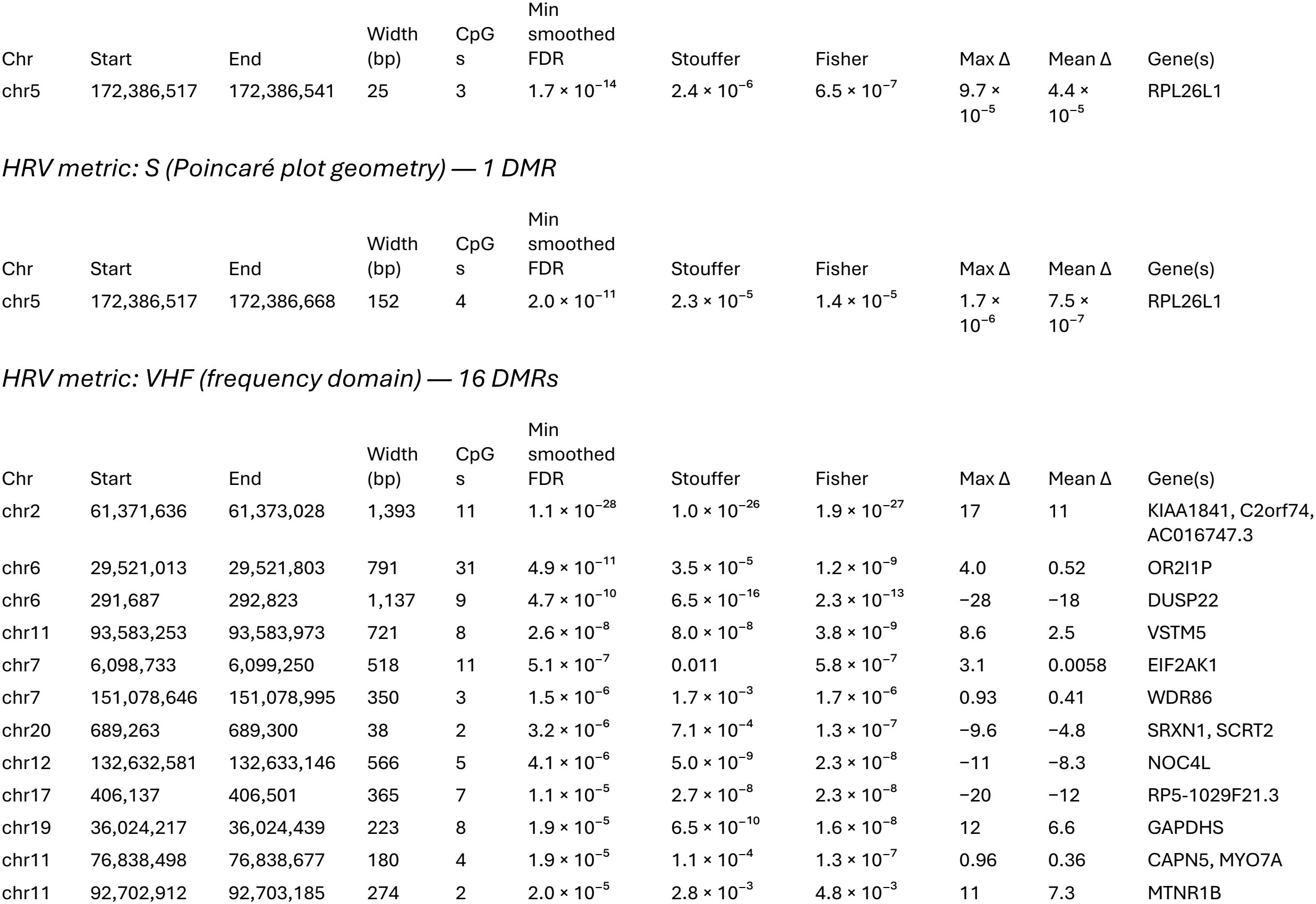
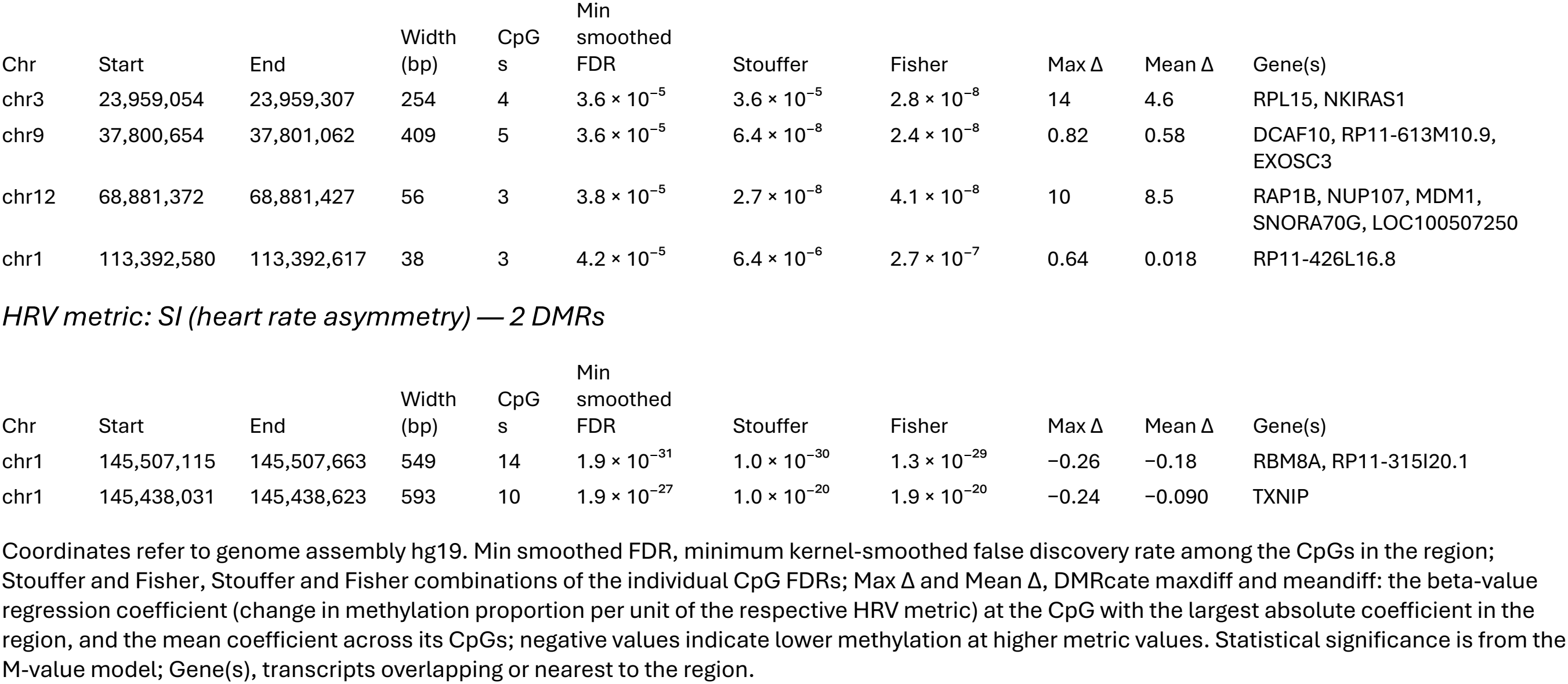
Differentially methylated regions associated with fetal HRV metrics at birth.

In total, we identified 20 DMRs across these four HRV metrics, encompassing 31 unique annotated genes (Table 2; DMRcate, minimum smoothed FDR < 0.05). The majority of DMRs (16 of 20) were associated with VHF. RPL26L1 was the only gene identified in DMRs for both TINN and S, with partially overlapping genomic coordinates on chromosome 5 (chr5:172,386,517–172,386,668).

DMR widths ranged from 25 bp to 1,393 bp, and DMRs contained 2 to 31 CpGs (Table 2; Supplementary Fig. S2). The most statistically significant DMRs were the two SI-associated regions at the RBM8A/RP11-315I20.1 and TXNIP loci on chromosome 1 (min smoothed FDR = 1.9 × 10⁻³¹ and 1.9 × 10⁻²⁷, respectively), both of which showed hypomethylation associated with higher SI. Among VHF-associated DMRs, the largest region (chr2:61,371,636–61,373,028, encompassing KIAA1841, C2orf74, and the lncRNA AC016747.3) was also the most significant (FDR = 1.1 × 10⁻²⁸). An interactive explorer of the DMR-associated genes is available at https://ewas-hrv.vercel.app/.

### Functional pathway analysis

To characterize the biological functions of the 31 DMR-associated genes, we performed literature-based curation using gene ontology annotations, curated pathway databases (Reactome, KEGG), and the SFARI gene database^10^ for ASD-specific evidence. Because these genes are associated with four distinct HRV metrics across different signal-analytical domains, they represent biologically diverse loci rather than a single molecular network. We organized them into six functional categories based on shared pathway membership and known biological roles (Fig. 2):

**Figure 2.**
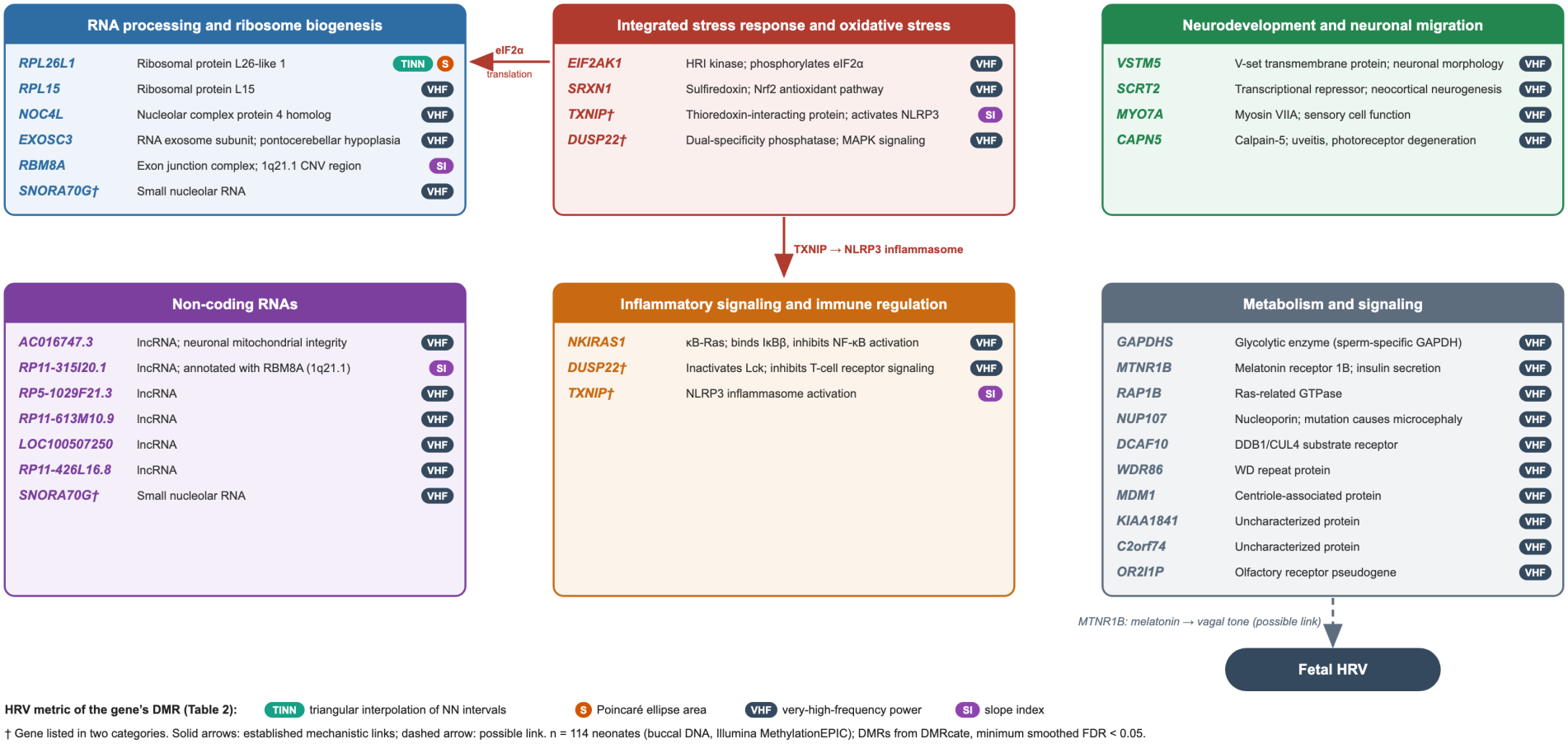
Functional organization and mechanistic interconnections of 31 DMR-associated genes. Genes are grouped into six functional categories (colored boxes): RNA processing and ribosome biogenesis (blue), integrated stress response and oxidative stress modulation (red), neurodevelopment and neuronal migration (green), inflammatory signaling and immune regulation (orange), non-coding RNAs (purple), and metabolism and signaling (grey). Arrows indicate known mechanistic links: the ISR (EIF2AK1) regulates translational output, connecting stress sensing to ribosome biogenesis; TXNIP activates the NLRP3 inflammasome, linking redox sensing to inflammatory signaling; and, as a possible link to HRV, MTNR1B encodes the melatonin receptor 1B, and melatonin increases cardiac vagal tone (dashed arrow). Genes appearing in multiple categories (e.g., TXNIP, DUSP22) are listed in both categories (†). The colored label beside each gene gives the HRV metric(s) (TINN, S, VHF, SI) of the DMR to which the gene is annotated (Table 2).

#### RNA processing and ribosome biogenesis

(RPL26L1, RPL15, NOC4L, EXOSC3, RBM8A, SNORA70G). Six of the 31 genes are involved in ribosome assembly, RNA quality control, or RNA modification. Ribosomal protein genes of the RPL and RPS families are upregulated in autistic cortical tissue and iPSC-derived neural progenitors^11^. EXOSC3 mutations cause pontocerebellar hypoplasia^12^, and RBM8A, a component of the exon junction complex, lies in the neurodevelopmental 1q21.1 copy-number-variant region and regulates cortical neurogenesis and astrocyte function^13,14^.

#### Integrated stress response and oxidative stress modulation

(EIF2AK1, SRXN1, TXNIP, DUSP22). EIF2AK1 encodes the heme-regulated kinase HRI, a key activator of the integrated stress response (ISR) that phosphorylates eIF2α under conditions including heme deficiency, oxidative stress, and mitochondrial dysfunction^15^. SRXN1 participates in the Nrf2 antioxidant pathway^16^. TXNIP is a multifunctional metabolic sensor involved in NLRP3 inflammasome activation, glucose sensing, and redox regulation, expressed in neurons, microglia, and astrocytes^17^. DUSP22 modulates MAPK signaling^18^ and inhibits T-cell receptor signaling by inactivating Lck^19^.

#### Neurodevelopment and neuronal migration

(VSTM5, SCRT2, MYO7A, CAPN5). VSTM5 regulates neuronal morphology and migration in the central nervous system^20^. SCRT2, a transcriptional repressor, modulates neurogenesis in the developing neocortex^21^. MYO7A is essential for sensory cell function^22^, and CAPN5 encodes a calcium-activated protease whose mutations cause autoimmune uveitis and photoreceptor degeneration^23^.

#### Inflammatory signaling and immune regulation

(NKIRAS1, DUSP22, TXNIP). NKIRAS1 negatively regulates NF-κB signaling by binding IκBβ and slowing its degradation^24^. These genes, together with TXNIP’s role in NLRP3 inflammasome activation, implicate inflammatory pathways in the observed associations.

#### Non-coding RNAs

(AC016747.3, RP5-1029F21.3, RP11-613M10.9, LOC100507250, RP11-426L16.8, RP11-315I20.1, SNORA70G). Seven of the 31 genes encode non-coding RNAs, including long non-coding RNAs (lncRNAs) and a small nucleolar RNA. AC016747.3 has been linked to neuronal mitochondrial integrity^25^. RP11-315I20.1 is annotated, together with RBM8A, to the SI-associated DMR on chromosome 1q21.1 (Table 2)^26^. The high proportion of non-coding RNA genes suggests multilayered epigenetic regulation.

#### Metabolism and signaling

(GAPDHS, MTNR1B, RAP1B, NUP107, DCAF10, WDR86, MDM1, KIAA1841, C2orf74, OR2I1P). GAPDHS encodes a spermatogenic glycolytic enzyme with reported ectopic expression relevant to metabolic reprogramming^27^. MTNR1B, the melatonin receptor 1B, mediates melatonin signaling, and a common variant in MTNR1B is associated with impaired early insulin secretion and type 2 diabetes^28^; acute melatonin administration increases cardiac vagal tone in healthy men, suggesting a possible link between this locus and HRV^29^. NUP107 encodes a nucleoporin of the nuclear pore complex, and a homozygous NUP107 mutation causes microcephaly^30^.

Although organized into distinct categories, these functional groups are not independent. The ISR (EIF2AK1) directly regulates translational output, linking stress sensing to ribosome biogenesis; oxidative stress modulators (SRXN1, TXNIP) feed into inflammatory signaling through NLRP3 inflammasome activation and NF-κB regulation; and the circadian axis (MTNR1B) provides a temporal regulatory layer over both autonomic function and inflammatory gene expression. These mechanistic interconnections are elaborated in the Discussion.

### Overlap with HRV domains discriminating ASD

The HRV metrics associated with DMRs in this study fall within the signal-analytical domains (Poincaré plot geometry, heart rate asymmetry, time domain) that overlap with those identified by Frasch et al.^9^ as the most informative for classifying ASD using machine learning. In that study, the top five HRV features, which contributed 77% of the model’s performance (AUC = 0.89), were mode skewness, SD2 (Poincaré geometry), PRSA, RMSSD, and moment coefficient of skewness (asymmetry measures). While the specific metrics are not identical, the shared domains — Poincaré geometry and heart rate asymmetry — suggest common autonomic substrates underlying both the epigenetic associations observed here and the ASD-specific HRV signatures identified previously.

### Associations at two years of age

We examined whether the DMR-HRV associations identified at birth persisted when EWAS was repeated at approximately two years of age in a subset of the original cohort (N = 64; 33 control, 31 stress; 56% retention rate). These samples were processed using the Illumina MethylationEPICv2 array and aligned to hg38. The stress-group model was adjusted for sex, cell-type estimates (CD4T, B cells, monocytes, neutrophils), and 11 surrogate variables; the HRV-metric models were adjusted for sex and the same cell-type estimates. No differentially methylated CpGs or DMRs were identified at this time point, neither in the primary stress-group EWAS (smallest FDR = 0.6) nor in the HRV-metric models, which tested the same 12 metrics as at birth (Supplementary Table S3). Side-by-side plots of the birth and two-year estimates at the 20 birth DMRs (Supplementary Fig. S1) show two-year estimates in the same direction and of similar size at several loci (for example KIAA1841/C2orf74, DUSP22, VSTM5 and MTNR1B), although no CpG reached significance at two years. The two-year cohort did not differ significantly from the full birth cohort on key demographic and clinical characteristics (all p > 0.1; Supplementary Table S1), and attrition was non-differential by stress group (retention: 56% control, 56% stress; Supplementary Table S2). Whether the absence of associations at two years reflects genuine biological resolution of neonatal epigenetic signatures, reduced statistical power from the smaller sample (approximately half the birth cohort), or residual selection effects cannot be determined from these data alone. Full details of the two-year EWAS–HRV analysis are provided in Supplementary Note 1.

## Discussion

We present a pipeline that integrates fetal HRV features from taECG with neonatal EWAS data, connecting two traditionally separate analytical domains — systems physiology and molecular epigenetics. Applied to a prospective cohort of 114 prenatally stressed mothers and controls, this approach identified 31 genes annotated to DMRs associated with fetal HRV metrics at birth. These associations did not persist at two years of age (N = 64, 56% retention), though this null finding is tempered by substantial cohort attrition.

### Methodological contribution

The primary contribution of this work is the analytical framework itself. Fetal HRV and neonatal EWAS have each been studied extensively in relation to prenatal adversity and neurodevelopmental outcomes, but independently. HRV captures the integrative output of autonomic regulation — a complex physiological readout shaped by neural, cardiac, and inflammatory processes^31,32^. EWAS captures the molecular footprint of environmental exposures at the level of DNA methylation^4^. By using dimensionality-reduced HRV features as continuous predictors in DMR analysis, we bridge these measurement scales, enabling the identification of epigenetic loci whose methylation state correlates with prenatal autonomic regulation.

The dimensionality reduction step is critical. The 62 HRV metrics computed from standard pipelines are highly intercorrelated, and naively testing each against the epigenome would inflate the multiple-testing burden while yielding largely redundant results. PCA-guided selection of non-redundant metrics provides a principled approach to reducing this redundancy while preserving information from distinct signal-analytical domains.

This pipeline is not specific to the prenatal stress context. It could be applied to any setting where concurrent HRV and epigenetic data are available, such as studies of aging, cardiovascular disease, or post-traumatic stress disorder. An interactive explorer of the DMR-associated genes (https://ewas-hrv.vercel.app/) accompanies this report.

### Biological findings as hypothesis-generating

The 31 DMR-associated genes are biologically heterogeneous — as expected for loci identified through associations with four distinct HRV metrics — yet they converge on an interconnected set of stress-responsive pathways. The most striking convergence is between the integrated stress response (ISR) and ribosome biogenesis. EIF2AK1 encodes HRI, a kinase that phosphorylates eIF2α under oxidative and mitochondrial stress, attenuating global translation while selectively upregulating stress-response genes^15^. Six of the 31 genes (RPL26L1, RPL15, NOC4L, EXOSC3, RBM8A, SNORA70G) are involved in ribosome assembly and RNA quality control — the direct downstream targets of ISR-mediated translational regulation. Ribosomal protein haploinsufficiency or defective ribosome biogenesis causes the ribosomopathies^33^, and mutations in ribosomal components and ribosome biogenesis factors cause neurodevelopmental syndromes with microcephaly, autism or intellectual disability^34^. This ISR–ribosome axis represents a mechanistically coherent pathway linking metabolic stress sensing to translational output.

A second convergence involves oxidative stress and inflammatory signaling. SRXN1 participates in antioxidant defense through the Nrf2 pathway^16^, while TXNIP sits at the intersection of redox sensing, glucose metabolism, and innate immunity through its activation of the NLRP3 inflammasome^17^. NKIRAS1, a negative regulator of NF-κB^24^, and DUSP22, a modulator of MAPK signaling and T-cell activation^18,19^, further implicate inflammatory pathways. The co-occurrence of ISR, redox, and inflammatory pathway genes within HRV-associated DMRs aligns with the neuroimmunometabolic hypothesis, which proposes that prenatal stress alters glial immunometabolic phenotypes through interconnected epigenetic, metabolic, and inflammatory cascades^1^.

The identification of MTNR1B — encoding melatonin receptor 1B — provides a possible link to autonomic physiology. Acute melatonin administration increases cardiac vagal tone and HRV in healthy men^29^, and MTNR1B variants are established risk loci for type 2 diabetes^28^ and gestational diabetes^35^. Epigenetic regulation of this locus in the context of fetal autonomic variation is a particularly compelling candidate for follow-up.

The high proportion of non-coding RNA genes (seven of 31) is notable. Long non-coding RNAs are increasingly recognized as regulators of gene expression networks in the brain^36^ and immune system^37^, and their inclusion among DMR-associated genes suggests that prenatal stress may act through regulatory RNA layers in addition to direct effects on protein-coding genes. RP11-315I20.1, annotated to the same SI-associated DMR as RBM8A on chromosome 1q21.1^26^, may participate in cis-regulatory control at the RBM8A locus, suggesting coordinated epigenetic regulation of coding and non-coding elements.

However, these functional interpretations must be treated as hypothesis-generating. The sample size is modest, the associations are correlational, and the direction of causality cannot be established. Whether differential methylation of these genes leads to functional changes in gene expression, protein levels, or cellular phenotypes in relevant tissues (brain, placenta, immune cells) remains to be determined. The convergence on biologically plausible pathways is encouraging but may also reflect ascertainment bias in gene-annotation databases.

### Convergence with ASD-associated HRV domains

The HRV metrics associated with neonatal DMRs in this study — Poincaré geometry (S), heart rate asymmetry (SI), and time-domain measures (TINN) — belong to the same signal-analytical domains previously shown to discriminate ASD from typical development and from other psychiatric conditions (conduct problems and depression)^9^. In that machine learning study, Poincaré plot measures (SD2) and asymmetry indices (mode skewness, moment coefficient of skewness) contributed most to classification. This domain-level convergence suggests that nonlinear and geometric properties of HRV may be particularly informative for capturing autonomic signatures associated with epigenetic variation and neurodevelopmental risk.

This convergence does not establish a causal chain from prenatal HRV to neonatal epigenetics to childhood ASD. Rather, it suggests that the autonomic features most relevant to neurodevelopmental classification may also be those most associated with the epigenetic landscape at birth, pointing toward shared underlying biology that warrants further investigation.

### Persistence of associations over time

The absence of significant DMR-HRV associations at two years of age could reflect several scenarios (Supplementary Note 1). First, the 44% attrition (114 to 64 participants) substantially reduces statistical power, making it difficult to detect moderate effect sizes. Second, although attrition was non-differential by stress group (56% retention in both groups), other unmeasured factors could introduce selection bias (Supplementary Tables S1–S2). Third, the result could reflect genuine biological dynamics: DNA methylation patterns are not static, and environmental influences after birth — nutrition, caregiving, immune challenges — may remodel the neonatal epigenetic landscape^38^. Paired analysis of methylation trajectories and group-by-time interaction models would address this question directly, but they require harmonization of the EPIC and EPICv2 platforms, which was beyond the scope of this study (Supplementary Note 1). Fourth, if the birth associations were driven by sampling variability in the original cohort, the two-year data may simply fail to replicate them; restricting the birth analysis to the participants retained at two years would address this possibility. Distinguishing among these explanations definitively requires larger cohorts with minimal attrition and longitudinal methylation profiling at multiple time points.

### Limitations

Several limitations should be considered. The sample size is modest, limiting statistical power for EWAS and reducing confidence in the identified DMRs. Buccal epithelial cells are a practical but imperfect surrogate for brain tissue. Buccal samples are likely more informative than blood for epigenome-wide studies of non-blood phenotypes^39^, and buccal methylation correlates with that of live brain tissue at a subset of CpGs^40^, but tissue-specific effects may be missed. Cell-type composition in neonatal buccal samples is poorly characterized, and although we adjusted for estimated cell-type composition to account for heterogeneity^41^, residual confounding cannot be excluded. The HRV metrics are derived from a single recording session at 32 weeks; repeated measurements would better characterize fetal autonomic regulation. Finally, the identified associations are correlational and cannot establish whether differential methylation is a cause, consequence, or independent correlate of HRV variation.

### Future directions

Validation of these findings in independent, larger cohorts is the immediate priority. Longitudinal designs with dense methylation sampling (birth, 6 months, 1 year, 2 years) and minimal attrition would clarify the temporal dynamics of HRV-associated epigenetic patterns. Functional validation of key candidate genes — particularly EIF2AK1, TXNIP, RBM8A, and NKIRAS1 — using cell-based models (e.g., iPSC-derived neurons and glia) would establish whether methylation differences lead to functional consequences. Integration with transcriptomic data from matched samples would strengthen the inference that DMRs affect gene expression. Application of this pipeline to other cohorts with concurrent HRV and epigenetic data would test the approach’s generalizability beyond the prenatal stress context.

## Methods

### Study design and population

We performed a prospective matched-control study in stressed mothers with controls matched 1:1 for parity, maternal age, and gestational age at study entry. Subjects were recruited between June 2016 and July 2019 from the Department of Obstetrics and Gynecology at Klinikum rechts der Isar, Technical University of Munich, a tertiary perinatology center serving approximately 2,000 mothers/newborns per year. Inclusion criteria were singleton pregnancies, maternal age 18–45 years, and third trimester (≥28 weeks’ gestation). Exclusion criteria were fetal growth restriction^42^, fetal malformations, serious maternal illness during pregnancy, and maternal drug or alcohol abuse.

The study was approved by the Ethics Committee of the Faculty of Medicine of the Technical University of Munich (registration number 151/16S) and registered at ClinicalTrials.gov (NCT03389178). All methods were performed in accordance with the relevant guidelines and regulations and with the Declaration of Helsinki. Written informed consent was obtained from all participants before inclusion in the study.

### Maternal stress assessment

Maternal psychosocial stress was measured using the German version of the Cohen Perceived Stress Scale (PSS-10)^43,44^, which measures perceived chronic stress, and the German version of the Prenatal Distress Questionnaire (PDQ)^45^, which assesses pregnancy-specific worries. PSS and PDQ scores were correlated using Spearman’s method.

### Fetal heart rate assessment

Transabdominal ECG (taECG) was recorded at 32 weeks’ gestation. Fetal and maternal R-peaks were detected separately using the SAVER algorithm^46^. Bivariate phase-rectified signal averaging (bPRSA) was used to compute the Fetal Stress Index (FSI), which quantifies the fetal heart rate response to maternal heart rate decelerations^7^.

### Neonatal and two-year sample collection and DNA extraction

Immediately after delivery, newborn buccal samples were obtained using the Oracollect-DNA kit (DNA Genotek, Canada). DNA was extracted using the PrepIT kit, quality-checked on 0.8% agarose gel and Nanodrop, and sex-verified by PCR. Buccal samples contain both saliva and cells from the oral cavity, including leukocytes and squamous epithelial cells. At two years of age, the samples were collected again in the same way.

### DNA methylation profiling

Bisulfite conversion of 500 ng DNA was performed using the EZ-DNA methylation kit. DNA methylation was assessed using the Illumina Infinium MethylationEPIC BeadChip array (>850,000 CpG sites). Arrays were scanned using an Illumina iScan reader and processed in GenomeStudio.

### Quality control and normalization

Raw data (idat files) were imported into R using the Bioconductor minfi package^47^. CpGs with below-background signal (detection p > 0.01) in five or more samples were filtered. Sex concordance between reported and methylation-predicted sex was confirmed. Probes with common SNPs near the methylation binding site were removed, and analysis was restricted to autosomal chromosomes. Probes were background-corrected using out-of-bound probes^48^ and normalized using functional normalization with two principal components of control probes^49^. β-values were converted to M-values for linear modeling. Eight surrogate variables were generated from M-values using the Bioconductor SVA package^50^ to account for unobserved variability, including cell-type composition^51,52^. The final analysis included 808,554 probes.

### Statistical analysis

#### Covariates

For the stress-group EWAS at birth, models were adjusted for newborn sex, gestational age at birth, Illumina plate factor, and eight surrogate variables. For the HRV-metric EWAS at birth, models included: HRV metric + newborn sex + gestational age at birth + Illumina plate factor + cell-type estimates (estimated using the FlowSorted.Blood.EPIC reference panel; note that no buccal-specific reference panel is available for the EPIC array, so blood-derived estimates serve as surrogate covariates for cell-type heterogeneity). For the two-year stress-group EWAS, models were adjusted for sex, cell-type proportions (CD4T, B cell, monocyte, neutrophil), and 11 surrogate variables; the two-year HRV-metric models included the HRV metric, sex, and the same four cell-type proportions.

#### Differentially methylated positions (DMPs)

Each CpG was tested for association with HRV metrics using the linear model: DNA methylation ∼ HRV metric + covariates, implemented in limma^53^. Significance was set at FDR < 0.05.

#### Differentially methylated regions (DMRs)

DMRs were identified using DMRcate^54^ (CpG-level FDR threshold 0.1 in cpg.annotate; lambda = 1,000, C = 2). DMRs were annotated with the symbols of overlapping transcripts or, where none overlapped, the nearest transcripts (Homo.sapiens annotation, genome assembly hg19).

### HRV computation

We computed 62 maternal and fetal HRV metrics using an established pipeline^55^ in 5-minute sliding windows with 2.5-minute overlap. Metrics spanned six domains: time domain (RMSSD, SDNN, TINN, and others), frequency domain (spectral power in the NeuroKit2 default bands: LF 0.04–0.15 Hz, HF 0.15–0.40 Hz and VHF 0.40–0.50 Hz), Poincaré plot geometry (SD1, SD2, S, CSI, CVI), heart rate fragmentation indices, heart rate asymmetry indices (GI, SI, AI, PI, and derived measures), and complexity indices (ApEn, SampEn, DFA, and others; Supplementary Table S4). For each subject, average values across windows were computed.

### Functional annotation

Protein-encoding genes annotated to significant DMRs were characterized through literature-based curation using gene ontology annotations, Reactome and KEGG pathway databases, and UniProt functional descriptions. The SFARI gene database^10^ was consulted for ASD-specific gene annotations (Supplementary Table S7). Genes were organized into functional categories based on shared pathway membership and known biological roles.

### Statistics and reproducibility

All statistical analyses were performed in R (version 4.4.0 for at-birth analysis; version 4.5.0 for two-year analysis). The EWAS analysis pipeline uses established Bioconductor packages (minfi, limma, SVA, DMRcate) with standard parameter settings. PCA was performed in base R on 61 variables (the 60 HRV metrics with values and segment duration). At birth, the Illumina MethylationEPIC array (hg19) was used; at two years, the MethylationEPICv2 array (hg38) was used. The birth EWAS model included: DNA methylation ∼ HRV metric + sex + gestational age at birth + Illumina plate + cell-type estimates. The two-year stress-group model included: DNA methylation ∼ stress group + sex + CD4T + B cell + monocyte + neutrophil proportions + 11 surrogate variables; the two-year HRV-metric models included: DNA methylation ∼ HRV metric + sex + the same four cell-type proportions. The analysis code is available from the corresponding author on request.

### Data availability

Due to participant privacy and ethics board restrictions, individual-level data cannot be shared publicly. DMR results are reported in Table 2 and Supplementary Tables S5 and S6, and an interactive explorer of the 31 DMR-associated genes is available at https://ewas-hrv.vercel.app/. The analysis code is available from the corresponding author on request. Requests for data access should be directed to the corresponding author and are subject to ethics approval.

## Acknowledgements

We thank all FELICITy participants, the nursing staff of the labor and delivery unit at Klinikum rechts der Isar, and Nadine Lindemann for technical assistance with the EPIC array. This work was supported by the University of Washington Intellectual and Developmental Disabilities Research Center (P50HD103524; TKB, JWM, MGF) and the University of Washington Interdisciplinary Center for Exposures, Diseases, Genomics and Environment (P30ES007033; TKB, JWM). MCA was supported by a Hans Fischer Senior Fellowship from the Institute for Advanced Study of the Technical University of Munich (IAS-TUM), and the Department of Obstetrics and Gynecology, Klinikum rechts der Isar, Technical University of Munich, provided funds to SML.

## Author contributions

RS conducted the DNA methylation experiments and the study-level data processing. RS, SML, MGF and MCA contributed to data collection management, data analysis, and manuscript writing and editing. MSM collected the two-year samples and entered them into the study database. JWM and TKB performed the statistical analysis and provided statistical advice. SML and MCA conceptualized the FELICITy project and were responsible for protocol development, data collection and management, and funding acquisition. MGF conceived the integration of fetal HRV with the EWAS, computed the fetal HRV metrics and drafted the manuscript. All authors read and approved the final manuscript.

