## Supplementary Information for "Integrating fetal heart rate variability with neonatal epigenome-wide association analysis: a pipeline connecting systems physiology and epigenetics"


### Supplementary Note 1: Two-year follow-up EWAS–HRV analysis

#### 1.1 Rationale

The primary analysis identified 31 genes annotated to differentially methylated regions (DMRs) associated with fetal heart rate variability (HRV) metrics in neonatal buccal samples. To determine whether these associations persist beyond the neonatal period, we repeated the epigenome-wide association study (EWAS) of the HRV metrics using buccal DNA samples collected at approximately two years of age from a subset of the original cohort.

#### 1.2 Two-year cohort

Buccal samples were collected at approximately two years of age, in the same way as at birth, from 64 participants who remained in the study (56% retention). The two-year cohort comprised 33 control-group and 31 stress-group participants.

**Supplementary Table S1.** Comparison of the birth cohort and the two-year follow-up cohort.

| Characteristic | Birth cohort (N = 114) | Two-year cohort (N = 64) | p-value |
| --- | --- | --- | --- |
| Maternal age, years, mean (SD) | 34.6 (4.5) | — | — |
| Gestational age at birth, weeks, mean (SD) | 39.6 (1.1) | — | $> 0.1$ |
| Newborn sex, male, n (%) | 62 (54%) | 33 (52%) | $> 0.1$ |
| Stress group, n (%) | 55 (48%) | 31 (48%) | $> 0.1$ |
| PSS-10 score, mean (SD) | 15.6 (7.8) | 15.8 (8.0) | $> 0.1$ |

The two-year subset was compared with the full birth cohort for the proportions of stress-group membership and sex and for mean PSS-10 score, Prenatal Distress Questionnaire (PDQ) score, maternal hair cortisol and gestational age at birth; all comparisons gave $p > 0.1$. Maternal age was not compared. PSS-10, Perceived Stress Scale; —, not available.

#### 1.3 Attrition analysis

To assess whether attrition depended on stress exposure, we compared participants who returned at two years with those lost to follow-up.

**Supplementary Table S2.** Retained versus lost-to-follow-up participants.

| Characteristic | Retained (N = 64) | Lost to follow-up (N = 50) | p-value |
| --- | --- | --- | --- |
| Stress group, n (%) | 31 (48%) | 24 (48%) | 1.0 |
| Control group, n (%) | 33 (52%) | 26 (52%) | 1.0 |
| Newborn sex, male, n (%) | 33 (52%) | 29 (58%) | 0.57 |

| Characteristic | Retained (N = 64) | Lost to follow-up (N = 50) | p-value |
| --- | --- | --- | --- |
| PSS-10 score, mean (SD) | 15.8 (8.0) | — | — |

p-values from two-sided Fisher’s exact tests on the counts shown. —, not available.

Attrition did not differ by stress group: 31 of 55 (56%) stress-group and 33 of 59 (56%) control-group participants were retained at two years.

#### 1.4 Methods of the two-year analysis

The two-year analysis followed the birth pipeline, with two platform differences: DNA was profiled with the Illumina MethylationEPICv2 array, and coordinates refer to genome assembly hg38 (EPIC array and hg19 at birth). CpGs with below-background signal (detection $p > 0.01$) in five or more samples and probes with a common SNP at the CpG or single-base-extension position were removed, data were normalized with functional normalization, and the sex chromosomes were excluded. Cell-type composition was estimated with estimateCellCounts2 and the FlowSorted.Blood.EPIC reference.

The stress-group EWAS used the model DNA methylation ~ stress group + sex + CD4T + B cell + monocyte + neutrophil proportions + 11 surrogate variables. The HRV-metric EWAS tested each of the 12 non-redundant HRV metrics selected at birth (Supplementary Table S5) with the model DNA methylation ~ HRV metric + sex + the same four cell-type proportions. CpG-level tests used limma; DMR calling with DMRcate (EPICv1 annotation, CpG-level FDR threshold 0.1) was prespecified for any metric with significant CpGs.

Because the birth and two-year data come from different arrays (EPIC, hg19; EPICv2, hg38), the birth DMR loci were compared between time points at the regional level, not probe by probe.

#### 1.5 Results at two years

No CpG was differentially methylated in the stress-group EWAS (smallest FDR = 0.6). The p-value distribution rose slightly towards zero, indicating weak signal that did not survive correction for multiple testing. A differential variability analysis of the stress groups also gave no significant results. In the HRV-metric EWAS, no CpG was differentially methylated as a function of any of the 12 HRV metrics, so no DMRs were called (Supplementary Table S3).

**Supplementary Table S3.** HRV-metric EWAS at two years of age.

| HRV metric | Domain | CpGs at FDR < 0.1 | DMRs |
| --- | --- | --- | --- |
| Median NN | Time domain | 0 | 0 |
| TINN | Time domain | 0 | 0 |
| VHF | Frequency domain | 0 | 0 |
| S | Poincaré plot geometry | 0 | 0 |
| SD1 | Poincaré plot geometry | 0 | 0 |
| Modified CSI | Poincaré plot geometry | 0 | 0 |
| PSS | Heart rate fragmentation | 0 | 0 |
| SI | Heart rate asymmetry | 0 | 0 |
| Ca | Heart rate asymmetry | 0 | 0 |
| Cd | Heart rate asymmetry | 0 | 0 |
| CorrDim | Complexity | 0 | 0 |
| Segment duration | Recording | 0 | 0 |

#### 1.6 Birth DMR loci at two years

For each of the 20 birth DMRs, the analysis plotted the birth and two-year estimates for the CpGs in and around the region (Supplementary Fig. S1). At several loci the two-year estimates within the DMR had the same direction and a similar size as at birth (for example KIAA1841/C2orf74, DUSP22, VSTM5 and MTNR1B), whereas at others the birth pattern was not apparent at two years. None of these CpGs reached significance at two years.

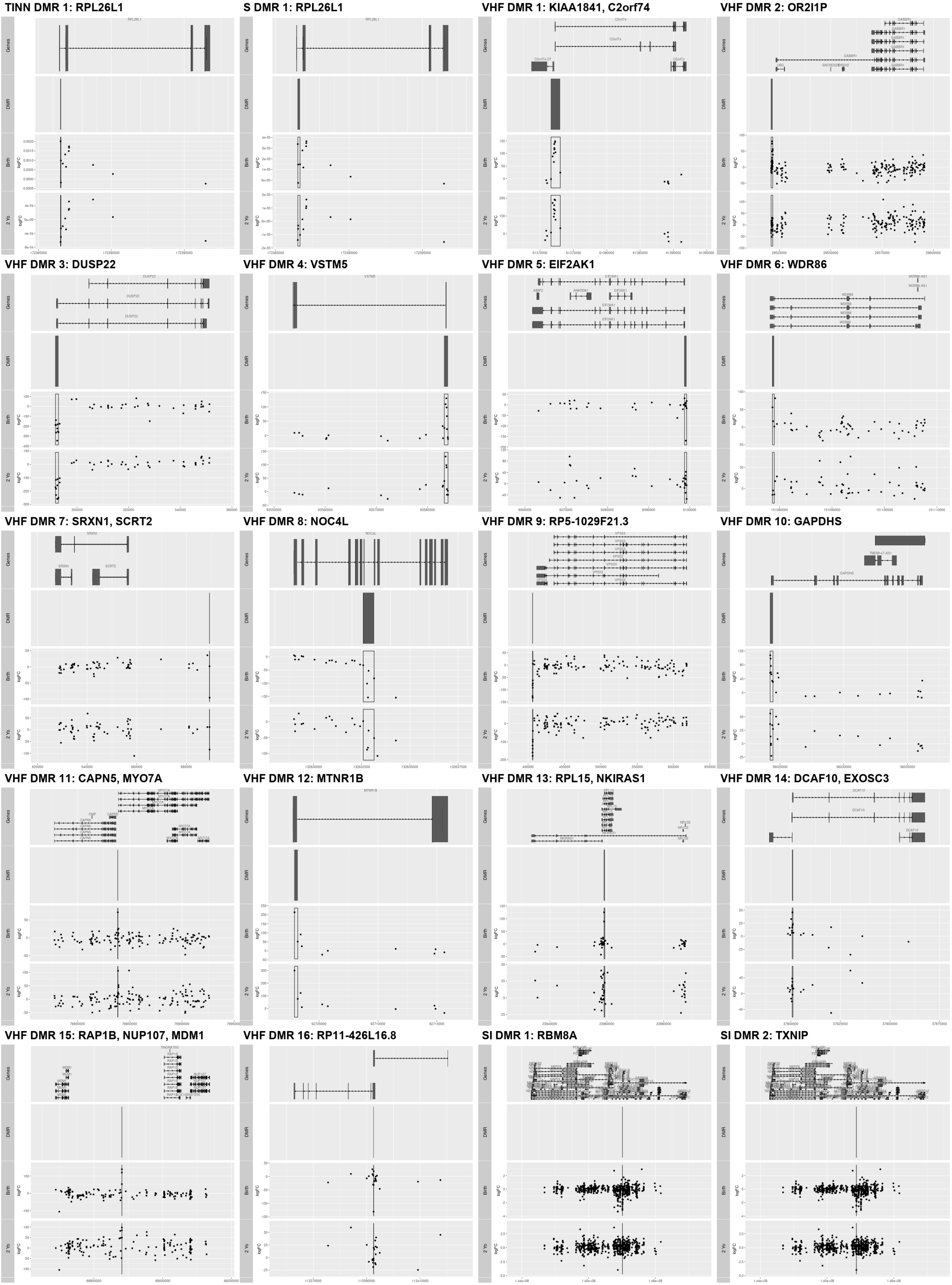

TINN DMR 1: RPL26L1
Genes: RPL26L1
DMR
Birth logFC: 0.0020 0.0015 0.0010 0.0005 0.0000 -0.0005
2 Yo logFC: 4e-04 0e+00 -4e-04 -8e-04
172385000 172390000 172395000

S DMR 1: RPL26L1
Genes: RPL26L1
DMR
Birth logFC: 4e-05 3e-05 2e-05 1e-05 0e+00
2 Yo logFC: 2e-05 1e-05 0e+00 -1e-05 -2e-05
172385000 172390000 172395000

VHF DMR 1: KIAA1841, C2orf74
Genes: C2orf74 C2orf74 C2orf74-DT C2orf74
DMR
Birth logFC: 150 100 50 0
2 Yo logFC: 200 100 0
61370000 61375000 61380000 61385000 61390000 61395000

VHF DMR 2: OR2I1P
Genes: GABBR1 GABBR1 GABBR1 GABBR1 GABBR1 UBD SNORD32B OR2H2 GABBR1
DMR
Birth logFC: 100 50 0 -50
2 Yo logFC: 100 50 0 -50 -100
29525000 29550000 29575000 29600000

VHF DMR 3: DUSP22
Genes: DUSP22 DUSP22 DUSP22
DMR
Birth logFC: 100 0 -100 -200 -300 -400
2 Yo logFC: 100 0 -100 -200 -300
300000 320000 340000 360000

VHF DMR 4: VSTM5
Genes: VSTM5
DMR
Birth logFC: 150 100 50 0
2 Yo logFC: 150 100 50 0 -50
93550000 93560000 93570000 93580000

VHF DMR 5: EIF2AK1
Genes: EIF2AK1 AIMP2 ANKRD61 EIF2AK1 EIF2AK1 EIF2AK1
DMR
Birth logFC: 50 0 -50 -100 -150 -200
2 Yo logFC: 120 80 40 0 -40
6060000 6070000 6080000 6090000 6100000

VHF DMR 6: WDR86
Genes: WDR86-AS1 WDR86-AS1 WDR86 WDR86 WDR86 WDR86
DMR
Birth logFC: 100 50 0 -50
2 Yo logFC: 50 0
151080000 151090000 151100000 151110000

VHF DMR 7: SRXN1, SCRT2
Genes: SRXN1 SRXN1 SCRT2
DMR
Birth logFC: 50 0 -50 -100
2 Yo logFC: 50 0 -50 -100
620000 640000 660000 680000

VHF DMR 8: NOC4L
Genes: NOC4L
DMR
Birth logFC: 0 -50 -100 -150
2 Yo logFC: 0 -50 -100
132630000 132632500 132635000 132637500

VHF DMR 9: RP5-1029F21.3
Genes: VPS53 VPS53 VPS53 VPS53 VPS53 VPS53 VPS53 VPS53
DMR
Birth logFC: 50 0 -50 -100 -150
2 Yo logFC: 0 -100 -200
400000 450000 500000 550000 600000 650000

VHF DMR 10: GAPDHS
Genes: TMEM147-AS1 GAPDHS
DMR
Birth logFC: 120 80 40 0
2 Yo logFC: 50 25 0 -25
36025000 36030000 36035000

VHF DMR 11: CAPN5, MYO7A
Genes: MYO7A MYO7A MYO7A MYO7A OMP CAPN5 CAPN5 CAPN5 MYO7A CAPN5 MYO7A CAPN5 MYO7A MYO7A
DMR
Birth logFC: 50 0 -50
2 Yo logFC: 100 50 0 -50
76800000 76850000 76900000 7695000

VHF DMR 12: MTNR1B
Genes: MTNR1B
DMR
Birth logFC: 250 200 150 100 50 0 -50
2 Yo logFC: 300 200 100 0
92705000 92710000 92715000

VHF DMR 13: RPL15, NKIRAS1
Genes: RPL15 RPL15 RPL15 RPL15 RPL15 RPL15 RPL15 RPL15 NR1D2 NR1D2 NKIRAS1 NKIRAS1 NR1D2
DMR
Birth logFC: 150 100 50 0 -50
2 Yo logFC: 50 25 0 -25
23940000 23960000 23980000

VHF DMR 14: DCAF10, EXOSC3
Genes: DCAF10 DCAF10 DCAF10
DMR
Birth logFC: 50 25 0 -25
2 Yo logFC: 40 0 -40
37800000 37825000 37850000 37875000

VHF DMR 15: RAP1B, NUP107, MDM1
Genes: SNORA70G RAP1B RAP1B RAP1B RAP1B RAP1B RAP1B RAP1B MDM1 MDM1 MDM1 MDM1 MDM1 NUP107 NUP107 NUP107 LOC100507250
DMR
Birth logFC: 100 0 -100
2 Yo logFC: 100 50 0 -50 -100
68800000 69000000 69200000

VHF DMR 16: RP11-426L16.8
Genes
DMR
Birth logFC: 50 0 -50 -100 -150
2 Yo logFC: 50 25 0 -25
113370000 113390000 113410000

SI DMR 1: RBM8A
Genes: PDE4DIP NBPF20 NBPF8 NBPF10 ITGA10 GPR89A NBPF12
DMR
Birth logFC: 2 0 -2 -4
2 Yo logFC: 2.5 0.0 -2.5 -5.0
1.44e+08 1.45e+08 1.46e+08

SI DMR 2: TXNIP
Genes: PDE4DIP NBPF20 NBPF8 NBPF10 ITGA10 GPR89A NBPF12
DMR
Birth logFC: 2 0 -2 -4
2 Yo logFC: 2.5 0.0 -2.5 -5.0
1.44e+08 1.45e+08 1.46e+08

**Supplementary Figure S1.** Birth DMR loci in the birth and two-year data. For each of the 20 DMRs associated with HRV metrics at birth (Table 2 of the main text), the panels show, from top to bottom, the transcripts in the region, the DMR, the log fold change per unit of the HRV metric for each CpG at birth, and the same estimate at two years; boxes mark the CpGs of the birth DMR. Panel titles give the HRV metric, the DMR number within that metric and the annotated genes.

#### 1.7 Analyses not performed

Paired analyses of methylation trajectories in participants with samples at both time points, and group-by-time interaction models, would require harmonizing the EPIC and EPICv2 probe sets and genome assemblies; they were not performed. A re-analysis of the birth data restricted to the 64 participants retained at two years was also not performed.

### Supplementary Note 2: HRV metric definitions

**Supplementary Table S4.** Definitions of the 62 HRV metrics computed.

*Time domain*

| Metric | Definition | Unit |
| --- | --- | --- |
| RMSSD | Root mean square of successive differences between adjacent NN intervals | ms |
| MeanNN | Mean of NN intervals | ms |
| SDNN | Standard deviation of NN intervals | ms |
| SDSD | Standard deviation of successive NN interval differences | ms |
| CVNN | Coefficient of variation of NN intervals (SDNN/MeanNN) | — |
| CVSD | Coefficient of variation of successive differences (RMSSD/MeanNN) | — |
| MedianNN | Median of NN intervals | ms |
| MadNN | Median absolute deviation of NN intervals | ms |
| MCVNN | Median-based coefficient of variation (MadNN/MedianNN) | — |
| IQRNN | Interquartile range of NN intervals | ms |
| pNN50 | Percentage of successive NN intervals differing by > 50 ms | % |
| pNN20 | Percentage of successive NN intervals differing by > 20 ms | % |
| TINN | Baseline width of the NN interval distribution by triangular interpolation | ms |
| HTI | HRV triangular index (number of NN intervals / height of the NN interval histogram) | — |

*Frequency domain*

| Metric | Definition | Unit |
| --- | --- | --- |
| ULF | Ultra-low-frequency power (no values in 5-minute windows; not analyzed) | a.u. (normalized to the maximum PSD value) |
| VLF | Very-low-frequency power (no values in 5-minute windows; not analyzed) | a.u. (normalized to the maximum PSD value) |
| LF | Low-frequency power (0.04–0.15 Hz) | a.u. (normalized to the maximum PSD value) |

| Metric | Definition | Unit |
| --- | --- | --- |
| HF | High-frequency power (0.15–0.40 Hz) | a.u. (normalized to the maximum PSD value) |
| VHF | Very-high-frequency power (0.40–0.50 Hz) | a.u. (normalized to the maximum PSD value) |
| LFHF | Ratio of LF to HF power | — |
| LFn | Normalized LF power (LF/total power) | — |
| HFn | Normalized HF power (HF/total power) | — |
| LnHF | Natural logarithm of HF power | — |

##### *Poincaré plot geometry*

| Metric | Definition | Unit |
| --- | --- | --- |
| SD1 | Short-term variability (dispersion perpendicular to the line of identity) | ms |
| SD2 | Long-term variability (dispersion along the line of identity) | ms |
| SD1SD2 | Ratio of SD1 to SD2 | — |
| S | Area of the Poincaré plot ellipse ($\pi \times SD1 \times SD2$) | $ms^2$ |
| CSI | Cardiac sympathetic index (SD2/SD1) | — |
| CVI | Cardiac vagal index, $\log_{10}(16 \times SD1 \times SD2)$ | — |
| Modified CSI | Modified cardiac sympathetic index, $(4 \times SD2)^2/(4 \times SD1)$ | ms |

##### *Heart rate fragmentation*

| Metric | Definition | Unit |
| --- | --- | --- |
| PIP | Percentage of inflection points of the NN interval series | % |
| IALS | Inverse of the average length of acceleration/deceleration segments | — |
| PSS | Percentage of NN intervals in short segments | % |
| PAS | Percentage of NN intervals in alternation segments | % |

##### *Heart rate asymmetry*

| Metric | Definition | Unit |
| --- | --- | --- |
| GI | Guzik’s index | — |
| SI | Slope index (phase angle of points above the line of identity relative to all points) | — |
| AI | Area index | — |
| PI | Porta’s index | — |
| C1d | Contribution of decelerations to short-term variability | — |
| C1a | Contribution of accelerations to short-term variability | — |
| SD1d | Short-term variability due to decelerations | ms |
| SD1a | Short-term variability due to accelerations | ms |
| C2d | Contribution of decelerations to long-term variability | — |
| C2a | Contribution of accelerations to long-term variability | — |
| SD2d | Long-term variability due to decelerations | ms |

| Metric | Definition | Unit |
| --- | --- | --- |
| SD2a | Long-term variability due to accelerations | ms |
| Cd | Contribution of decelerations to total variability | — |
| Ca | Contribution of accelerations to total variability | — |
| SDNNd | Total variability due to decelerations | ms |
| SDNNa | Total variability due to accelerations | ms |

##### *Complexity*

| Metric | Definition | Unit |
| --- | --- | --- |
| ApEn | Approximate entropy | — |
| SampEn | Sample entropy | — |
| MSE | Multiscale entropy | — |
| CMSE | Composite multiscale entropy | — |
| RCMSE | Refined composite multiscale entropy | — |
| DFA | Detrended fluctuation analysis ($\alpha$ exponent) | — |
| CorrDim | Correlation dimension | — |
| Optimal time delay | Optimal time delay for phase-space reconstruction | — |
| FuzzEn | Fuzzy entropy | — |
| FuzzEnMSE | Multiscale fuzzy entropy | — |
| FuzzEnRCMSE | Refined composite multiscale fuzzy entropy | — |
| cApEn | Corrected approximate entropy | — |

The analyses in the main text also used the recording segment duration (s), so the dimensionality reduction covered 61 variables: the 60 metrics with values and segment duration.

#### Supplementary Note 3: Selection of non-redundant HRV metrics

The principal component analysis (PCA) and correlation analysis of the 61 variables are shown in Fig. 1 of the main text. Metrics were selected in two steps. First, six variables were separated from the main cluster in the PCA (PC1 score $< -1$): S, TINN, segment duration, mean NN interval, median NN interval and modified CSI. Second, the most representative member of each block of highly correlated metrics was selected: Ca, VHF, Cd, CorrDim, SD1, PSS and SI. The mean NN interval was not carried forward, giving the 12 metrics tested against the methylome.

**Supplementary Table S5.** Non-redundant HRV metrics tested in the EWAS.

| Metric | Domain | Reason for selection | DMRs at birth |
| --- | --- | --- | --- |
| S | Poincaré plot geometry | Separated in PCA | 1 |
| TINN | Time domain | Separated in PCA | 1 |
| Median NN | Time domain | Separated in PCA | 0 |
| Modified CSI | Poincaré plot geometry | Separated in PCA | 0 |
| Segment duration | Recording | Separated in PCA | 21 |
| VHF | Frequency domain | Correlated-block representative | 16 |
| SI | Heart rate asymmetry | Correlated-block representative | 2 |
| Ca | Heart rate asymmetry | Correlated-block representative | 0 |
| Cd | Heart rate asymmetry | Correlated-block representative | 0 |
| CorrDim | Complexity | Correlated-block representative | 0 |
| SD1 | Poincaré plot geometry | Correlated-block representative | 0 |

| Metric | Domain | Reason for selection | DMRs at birth |
| --- | --- | --- | --- |
| PSS | Heart rate fragmentation | Correlated-block representative | 0 |

### Supplementary Note 4: DMR results at birth

The 20 DMRs associated with TINN, S, VHF and SI are listed in Table 2 of the main text, and plots of each are shown in Supplementary Fig. S2. Recording segment duration, which describes the analyzed recording rather than fetal autonomic regulation, was associated with 21 further DMRs (Supplementary Table S6); these are not interpreted in the main text.

**Supplementary Table S6.** DMRs associated with recording segment duration at birth.

| Chr | Start | End | Width (bp) | CpGs | Min smoothed FDR | Stouffer | Fisher | Max Δ | Mean Δ | Gene(s) |
| --- | --- | --- | --- | --- | --- | --- | --- | --- | --- | --- |
| chr7 | 63,505,584 | 63,506,261 | 678 | 9 | $2.3 \times 10^{-8}$ | $1.6 \times 10^{-13}$ | $6.3 \times 10^{-12}$ | $-2.4 \times 10^{-3}$ | $-1.2 \times 10^{-3}$ | ZNF727, RP11-3N2.13 |
| chr13 | 103,411,826 | 103,412,503 | 678 | 4 | $6.4 \times 10^{-7}$ | $8.3 \times 10^{-10}$ | $3.2 \times 10^{-9}$ | $-1.5 \times 10^{-3}$ | $-1.1 \times 10^{-3}$ | CCDC168 |
| chr15 | 73,627,131 | 73,627,612 | 482 | 5 | $8.2 \times 10^{-7}$ | $4.4 \times 10^{-11}$ | $8.6 \times 10^{-10}$ | $-1.5 \times 10^{-3}$ | $-1.2 \times 10^{-3}$ | RP11-272D12.1, HCN4 |
| chr8 | 99,984,350 | 99,985,049 | 700 | 5 | $1.1 \times 10^{-6}$ | $1.6 \times 10^{-7}$ | $2.1 \times 10^{-8}$ | $-2.4 \times 10^{-3}$ | $-9.1 \times 10^{-4}$ | OSR2 |
| chr7 | 65,420,025 | 65,420,434 | 410 | 5 | $1.0 \times 10^{-5}$ | $1.6 \times 10^{-8}$ | $8.8 \times 10^{-8}$ | $-2.2 \times 10^{-3}$ | $-8.6 \times 10^{-4}$ | VKORC1L1 |
| chr16 | 1,583,463 | 1,584,118 | 656 | 10 | $1.3 \times 10^{-5}$ | $8.4 \times 10^{-10}$ | $3.9 \times 10^{-8}$ | $-1.6 \times 10^{-3}$ | $-1.0 \times 10^{-3}$ | TMEM204, IFT140 |
| chr5 | 145,484,204 | 145,484,705 | 502 | 4 | $1.6 \times 10^{-5}$ | $3.4 \times 10^{-8}$ | $4.7 \times 10^{-8}$ | $-9.1 \times 10^{-4}$ | $-5.5 \times 10^{-4}$ | RP11-118M9.3 |
| chr21 | 31,972,506 | 31,972,923 | 418 | 5 | $1.7 \times 10^{-5}$ | $1.6 \times 10^{-7}$ | $4.0 \times 10^{-7}$ | $-9.1 \times 10^{-4}$ | $-6.9 \times 10^{-4}$ | KRTAP22-1 |
| chr22 | 47,022,167 | 47,022,618 | 452 | 5 | $2.4 \times 10^{-5}$ | $3.1 \times 10^{-8}$ | $8.8 \times 10^{-8}$ | $3.5 \times 10^{-3}$ | $1.8 \times 10^{-3}$ | GRAMD4 |
| chr16 | 50,715,135 | 50,715,558 | 424 | 8 | $2.4 \times 10^{-5}$ | $1.3 \times 10^{-9}$ | $2.1 \times 10^{-8}$ | $-1.1 \times 10^{-3}$ | $-7.5 \times 10^{-4}$ | SNX20 |
| chr1 | 111,412,725 | 111,412,802 | 78 | 3 | $2.8 \times 10^{-5}$ | $1.1 \times 10^{-7}$ | $4.0 \times 10^{-7}$ | $-8.2 \times 10^{-4}$ | $-6.7 \times 10^{-4}$ | CD53 |
| chr20 | 58,427,936 | 58,427,984 | 49 | 4 | $3.4 \times 10^{-5}$ | $4.8 \times 10^{-9}$ | $3.7 \times 10^{-8}$ | $-1.1 \times 10^{-3}$ | $-7.5 \times 10^{-4}$ | PHACTR3 |
| chr6 | 28,543,043 | 28,543,262 | 220 | 3 | $3.4 \times 10^{-5}$ | $1.5 \times 10^{-5}$ | $1.5 \times 10^{-5}$ | $-9.7 \times 10^{-4}$ | $-5.2 \times 10^{-4}$ | SCAND3 |
| chr11 | 102,402,808 | 102,402,941 | 134 | 2 | $3.4 \times 10^{-5}$ | $4.1 \times 10^{-7}$ | $8.3 \times 10^{-7}$ | $-1.0 \times 10^{-3}$ | $-9.4 \times 10^{-4}$ | MMP7 |
| chr10 | 133,747,754 | 133,748,048 | 295 | 8 | $3.4 \times 10^{-5}$ | $2.5 \times 10^{-7}$ | $5.1 \times 10^{-8}$ | $-6.4 \times 10^{-4}$ | $-3.5 \times 10^{-4}$ | PPP2R2D |
| chr19 | 29,218,101 | 29,218,302 | 202 | 3 | $3.6 \times 10^{-5}$ | $1.9 \times 10^{-6}$ | $7.9 \times 10^{-6}$ | $-4.5 \times 10^{-3}$ | $-3.6 \times 10^{-3}$ | AC005307.3 |
| chr3 | 24,728,735 | 24,728,905 | 171 | 2 | $4.0 \times 10^{-5}$ | $5.6 \times 10^{-6}$ | $1.3 \times 10^{-5}$ | $-7.8 \times 10^{-4}$ | $-6.3 \times 10^{-4}$ | uc021wue.1 |
| chr8 | 91,951,734 | 91,951,753 | 20 | 2 | $4.6 \times 10^{-5}$ | $3.1 \times 10^{-4}$ | $3.9 \times 10^{-4}$ | $-3.9 \times 10^{-4}$ | $-2.7 \times 10^{-4}$ | NECAB1 |
| chr16 | 2,908,060 | 2,908,187 | 128 | 3 | $4.7 \times 10^{-5}$ | $4.7 \times 10^{-4}$ | $4.0 \times 10^{-4}$ | $4.6 \times 10^{-4}$ | $2.7 \times 10^{-4}$ | LA16c-325D7.1, PRSS22 |
| chr20 | 57,485,765 | 57,485,837 | 73 | 6 | $4.8 \times 10^{-5}$ | $8.2 \times 10^{-7}$ | $8.5 \times 10^{-7}$ | $-8.4 \times 10^{-4}$ | $-2.7 \times 10^{-4}$ | GNAS |
| chr20 | 54,987,020 | 54,987,140 | 121 | 3 | $4.8 \times 10^{-5}$ | $3.6 \times 10^{-5}$ | $1.2 \times 10^{-4}$ | $-1.5 \times 10^{-3}$ | $-1.3 \times 10^{-3}$ | CASS4 |

Coordinates refer to genome assembly hg19. Columns as in Table 2 of the main text; Max Δ and Mean Δ are per second of segment duration.

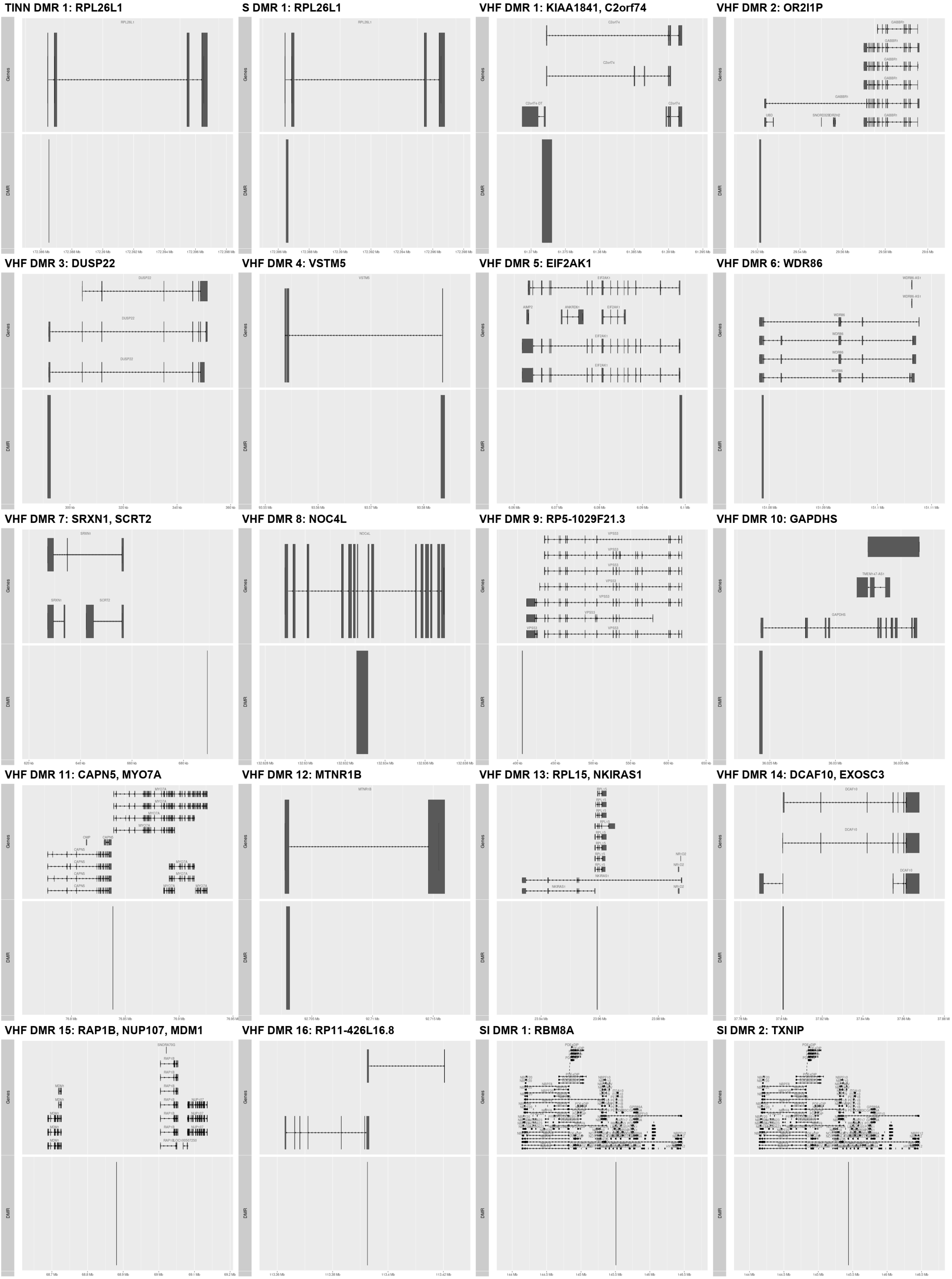

TINN DMR 1: RPL26L1
Genes
RPL26L1
DMR
172.386 Mb 172.388 Mb 172.39 Mb 172.392 Mb 172.394 Mb 172.396 Mb 172.398 Mb

S DMR 1: RPL26L1
Genes
RPL26L1
DMR
172.386 Mb 172.388 Mb 172.39 Mb 172.392 Mb 172.394 Mb 172.396 Mb 172.398 Mb

VHF DMR 1: KIAA1841, C2orf74
Genes
C2orf74
C2orf74
C2orf74-DT C2orf74
DMR
61.37 Mb 61.375 Mb 61.38 Mb 61.385 Mb 61.39 Mb 61.395 Mb

VHF DMR 2: OR2I1P
Genes
GABBR1
GABBR1
GABBR1
GABBR1
GABBR1
UBD SNORD32B OR2H2 GABBR1
DMR
29.52 Mb 29.54 Mb 29.56 Mb 29.58 Mb 29.6 Mb

VHF DMR 3: DUSP22
Genes
DUSP22
DUSP22
DUSP22
DMR
300 kb 320 kb 340 kb 360 kb

VHF DMR 4: VSTM5
Genes
VSTM5
DMR
93.55 Mb 93.56 Mb 93.57 Mb 93.58 Mb

VHF DMR 5: EIF2AK1
Genes
EIF2AK1
AIMP2 ANKRD61 EIF2AK1
EIF2AK1
EIF2AK1
DMR
6.06 Mb 6.07 Mb 6.08 Mb 6.09 Mb 6.1 Mb

VHF DMR 6: WDR86
Genes
WDR86-AS1
WDR86-AS1
WDR86
WDR86
WDR86
WDR86
DMR
151.08 Mb 151.09 Mb 151.1 Mb 151.11 Mb

VHF DMR 7: SRXN1, SCRT2
Genes
SRXN1
SRXN1 SCRT2
DMR
620 kb 640 kb 660 kb 680 kb

VHF DMR 8: NOC4L
Genes
NOC4L
DMR
132.628 Mb 132.63 Mb 132.632 Mb 132.634 Mb 132.636 Mb 132.638 Mb

VHF DMR 9: RP5-1029F21.3
Genes
VPS53
VPS53
VPS53
VPS53
VPS53
VPS53
VPS53 VPS53
DMR
400 kb 450 kb 500 kb 550 kb 600 kb 650 kb

VHF DMR 10: GAPDHS
Genes
TMEM147-AS1
GAPDHS
DMR
36.025 Mb 36.03 Mb 36.035 Mb

VHF DMR 11: CAPN5, MYO7A
Genes
MYO7A
MYO7A
MYO7A
MYO7A
OMP CAPN5
CAPN5
CAPN5 MYO7A
CAPN5 MYO7A
CAPN5 MYO7A MYO7A
DMR
76.8 Mb 76.85 Mb 76.9 Mb 76.95 M

VHF DMR 12: MTNR1B
Genes
MTNR1B
DMR
92.705 Mb 92.71 Mb 92.715 Mb

VHF DMR 13: RPL15, NKIRAS1
Genes
RPL15
RPL15
RPL15
RPL15
RPL15
RPL15
RPL15 NR1D2
RPL15 NR1D2
NKIRAS1
NKIRAS1 NR1D2
DMR
23.94 Mb 23.96 Mb 23.98 Mb

VHF DMR 14: DCAF10, EXOSC3
Genes
DCAF10
DCAF10
DCAF10
DMR
37.78 Mb 37.8 Mb 37.82 Mb 37.84 Mb 37.86 Mb 37.88 M

VHF DMR 15: RAP1B, NUP107, MDM1
Genes
SNORA70G
RAP1B
RAP1B
MDM1 RAP1B
MDM1 RAP1B NUP107
MDM1 RAP1B NUP107
MDM1 RAP1B NUP107
MDM1 RAP1B LOC100507250
DMR
68.7 Mb 68.8 Mb 68.9 Mb 69 Mb 69.1 Mb 69.2 Mb

VHF DMR 16: RP11-426L16.8
Genes
DMR
113.36 Mb 113.38 Mb 113.4 Mb 113.42 Mb

SI DMR 1: RBM8A
Genes
PDE4DIP
NBPF20
LOC653513
NBPF10
NBPF8
NBPF9
ITGA10
PEX11B
GPR89A
PPIAL4A
NUDT17
PDZK1
NBPF12
DMR
144 Mb 144.5 Mb 145 Mb 145.5 Mb 146 Mb 146.5 Mb

SI DMR 2: TXNIP
Genes
PDE4DIP
NBPF20
LOC653513
NBPF10
NBPF8
NBPF9
ITGA10
PEX11B
GPR89A
PPIAL4A
NUDT17
PDZK1
NBPF12
DMR
144 Mb 144.5 Mb 145 Mb 145.5 Mb 146 Mb 146.5 Mb

**Supplementary Figure S2.** DMRs associated with fetal HRV metrics at birth. For each of the 20 DMRs in Table 2 of the main text, the panels show, from top to bottom, the transcripts in the region, the DMR, and the log fold change per unit of the HRV metric for each CpG at birth; the box marks the CpGs of the DMR. Panel titles give the HRV metric, the DMR number within that metric and the annotated genes.

#### Supplementary Note 5: SFARI gene database cross-reference

**Supplementary Table S7.** The 31 DMR-associated genes in the SFARI Gene database (release 2026 Q3, checked 8 December 2026) and in Table 1 of Frasch et al. (2023; main-text ref. 1). Gene descriptions as in Fig. 2 of the main text.

| Gene | HRV metric | In SFARI? | SFARI evidence | In Frasch 2023 Table 1? | Notes |
| --- | --- | --- | --- | --- | --- |
| RPL26L1 | TINN, S | No | — | No | Ribosomal protein L26-like 1 |
| KIAA1841 | VHF | No | — | No | Uncharacterized protein |
| C2orf74 | VHF | No | — | No | Uncharacterized protein |
| AC016747.3 | VHF | No | — | No | lncRNA linked to neuronal mitochondrial integrity |
| OR2I1P | VHF | No | — | No | Olfactory receptor pseudogene |
| DUSP22 | VHF | No | — | No | Dual-specificity phosphatase; inactivates Lck, inhibits T-cell receptor signaling |
| VSTM5 | VHF | No | — | No | V-set transmembrane protein; neuronal morphology |
| EIF2AK1 | VHF | No | — | No | HRI kinase of the integrated stress response; phosphorylates eIF2α |
| WDR86 | VHF | No | — | No | WD repeat protein |
| SRXN1 | VHF | No | — | No | Sulfiredoxin; Nrf2 antioxidant pathway |
| SCRT2 | VHF | No | — | No | Transcriptional repressor; neocortical neurogenesis |
| NOC4L | VHF | No | — | No | Nucleolar complex protein 4 homolog; ribosome biogenesis |
| RP5-1029F21.3 | VHF | No | — | No | lncRNA |
| GAPDHS | VHF | No | — | No | Glycolytic enzyme (sperm-specific GAPDH) |
| CAPN5 | VHF | No | — | No | Calpain-5; uveitis, photoreceptor degeneration |
| MYO7A | VHF | Yes | Gene score 3 (suggestive evidence); 7 reports | No | Sensory cell function; hearing/vision |

| Gene | HRV metric | In SFARI? | SFARI evidence | In Frasch 2023 Table 1? | Notes |
| --- | --- | --- | --- | --- | --- |
| MTNR1B | VHF | No | — | No | Melatonin receptor 1B; insulin secretion |
| RPL15 | VHF | No | — | No | Ribosomal protein L15 |
| NKIRAS1 | VHF | No | — | No | κB-Ras; binds IκBβ, inhibits NF-κB activation |
| DCAF10 | VHF | No | — | No | DDB1/CUL4 substrate receptor |
| RP11-613M10.9 | VHF | No | — | No | lncRNA |
| EXOSC3 | VHF | No | — | No | RNA exosome subunit; pontocerebellar hypoplasia |
| RAP1B | VHF | No | — | No | Ras-related GTPase |
| NUP107 | VHF | No | — | No | Nucleoporin; mutation causes microcephaly |
| MDM1 | VHF | No | — | No | Centriole-associated protein |
| SNORA70G | VHF | No | — | No | Small nucleolar RNA |
| LOC100507250 | VHF | No | — | No | lncRNA |
| RP11-426L16.8 | VHF | No | — | No | lncRNA |
| RBM8A | SI | No | — | No | Exon junction complex; in the 1q21.1 copy-number-variant region; regulates cortical neurogenesis (main-text ref. 13) |
| RP11-315I20.1 | SI | No | — | No | lncRNA; annotated with RBM8A (1q21.1) |
| TXNIP | SI | No | — | No | Thioredoxin-interacting protein; activates the NLRP3 inflammasome |

Of the 31 DMR-associated genes, one is listed in the SFARI Gene database: MYO7A (gene score 3, suggestive evidence). RBM8A is not listed in SFARI Gene, but it lies in the 1q21.1 copy-number-variant region and regulates cortical neurogenesis (main-text ref. 13). None of the 31 genes appears in Table 1 of Frasch et al. (2023) or elsewhere in that paper. The correspondence with its neuroimmunometabolic framework is at the level of pathways (integrated stress response, oxidative stress and inflammatory signaling; main text), not individual genes. This is expected, because that table was compiled from the literature on glial responses to inflammation and stress, whereas the present genes come from a data-driven EWAS.
